# Brain Specializations for Reading Music and Words: A 7-Tesla fMRI Study in Musicians and Non-Musicians

**DOI:** 10.64898/2026.12.08.771195

**Authors:** Suzanne Hébrard, Étienne Abassi, Emily Coffey, Sarah Gonzalez Merino, Robert J. Zatorre, Laurent Cohen

## Abstract

Humans have invented graphic symbolic systems for words and music. Using 7-Tesla fMRI, we investigated how the visual cortex supports the perception of musical notation, and how this specialization relates to that for written words. Seventeen expert musicians and 19 musically illiterate participants viewed written words, single-staff measures of notes (crossing the presence or absence of melodic and rhythmic structure), signatures (clefs and accidentals), and matched scrambled controls, while performing a simple oddball detection task. We combined group-level analyses with individual-level, voxel-wise characterization of category sensitivity and selectivity. Group analyses revealed a tripartite organization: Words activated a strictly left-lateralized ventral system centered on the Visual Word Form Area (VWFA); Notes recruited the bilateral lateral occipital cortex (LOC) and intraparietal sulcus (IPS), spanning ventral and dorsal streams; Signatures engaged a right-predominant ventral territory plus the IPS. Individual analyses showed most responsive voxels were sensitive to a single symbol type, with jointly sensitive voxels fewer than predicted under statistical independence, indicating mutual exclusivity. Thus, macroscopic overlap largely reflects the interleaving of distinct, rather than shared, neural populations. Sensitivity to melodic and rhythmic structure was found mostly in musicians, in distinct voxels and regions of the posterior occipital, LOC and IPS regions. The overall topography of activations was largely independent of musical expertise, which mainly sharpened the extraction of melody and rhythm. Successful notations may thus exploit the pre-existing architecture of the visual cortex, mapping informationally distinct dimensions onto visually and neurally separable channels.

## 1. Introduction

### 1.1. Visual symbols

Over the past millennia, humans have invented graphic symbolic systems that allow them to preserve and share cognitive constructs in a durable visual form. Words, numbers, and music can all be written down using elementary signs and their recursive combinations. This cultural invention, on which much of modern civilization is predicated, rests on plasticity, the brain’s capacity to change under the effect of experience (Dehaene & Cohen, 2007), and on cortical specialization, whereby specific functions become ascribed to dedicated brain regions (Cohen & Dehaene, 2004). Each of these symbolic systems involves a visual recognition stage, in which the graphic symbols are identified from their visual features, and subsequent stages in which domain-specific meaning is extracted, linguistic content for words, numerical magnitude for numbers, or melodic and rhythmic structure for music. The present study focuses on the visual recognition stage of musical notation: how the visual cortex comes to recognize musical notation, and whether it does so through mechanisms that are shared with or distinct from those supporting word reading.

#### 1.1.1. The case of word reading

Word reading is currently the best-studied case of how the human brain acquires a complex and specialized graphic symbolic system. In literate individuals only, a sector within the left ventral occipitotemporal cortex (VOTC), termed the Visual Word Form Area (VWFA) shows specialization for letters strings over other images (Dehaene et al., 2010). This tuning is selective for a given script (Baker et al., 2007; Zhan et al., 2023) and it emerges progressively during reading acquisition (Ben-Shachar et al., 2011; Brem et al., 2010; Dehaene-Lambertz et al., 2018). This specialized region serves as an interface between the visual system and the language network, feeding distant areas supporting semantics and phonology (López-Barroso et al., 2020; Thiebaut de Schotten et al., 2014).

Recent evidence indicates that specialization within the VOTC operates at a remarkably fine spatial grain. High-resolution 7-Tesla functional magentic resonance imaging has revealed that, within the VWFA itself, distinct cortical patches show preferential responses to different writing systems, such as Chinese characters versus alphabetic scripts (Zhan et al., 2023). This raises the question of whether similarly fine-grained specialization may exist for other symbolic systems, in particular music notation.

#### 1.1.2. Musical notation

Historically, the occidental musical notation starts with *Neumes*, symbols placed above the text to indicate the melodic contour of each syllable, while no specific pitch or rhythm were indicated (Strayer, 2013; Treitler, 1989). The system evolved to provide increasingly specific instructions for performance, including pitch, rhythm, dynamics, or articulation, eventually becoming the modern Western musical notation system.

This system, which has become dominant worldwide, takes advantage of a rich set of visual features. It requires shape recognition, akin to letter identification, for the processing of symbols such as clefs (treble, bass and other clefs), accidentals (sharps, flats, naturals), time signatures, and the shapes, colors, and stems of the notes themselves. Moreover, distinctly from text, music notation relies critically on spatial coding: pitch is encoded by the vertical placement of note heads on a five-line staff, such that spatial position directly maps onto pitch height. These two types of visual information are intimately linked, as clefs and key signatures establish the interpretive framework within which the spatial position of notes codes for pitch. Additionally, as the second fundamental dimension of music (Mehr, 2025), rhythm is primarily conveyed through systematic minor variations in the shape of note symbols and the lines extending from them to indicate whole, half, quarter notes, etc. Furthermore, unlike written text, musical notation represents information that occurs simultaneously in time, such as rhythm and pitch, or multiple notes participating in chords or parallel voices. Musical notation thus shares some similarities with text, but also differs from it in many ways, suggesting that the same may be true of the brain processes involved in reading them.

### 1.2. Brain mechanisms of music reading

Studies of brain-damaged patients provide a host of double dissociations between music and language, in the form of aphasia without amusia (Signoret et al., 1987), and of amusia without aphasia (Peretz et al., 1997). Like aphasia, amusia is itself subdivided into multiple variants differentially impairing the processing of rhythm, melody, or other musical dimensions (Peretz, 1993; Peretz & Zatorre, 2005; Roux et al., 2007). This dissociated pattern fits with distinct brain activations induced by various music as opposed to language tasks (Chen et al., 2023; Norman-Haignere et al., 2015), and with differential patterns in right vs left auditory cortex associated with different components of musical processes (Albouy et al., 2020; Kasdan et al., 2022). Unfortunately, neural evidence is much more limited on the specific issue of specialization for the processing of visual musical symbols.

On the one hand, skilled musicians suffering from pure alexia following left VOTC lesions, including Dejerine’s seminal report, typically present with both word and music reading impairments (Beversdorf & Heilman, 1998; Dejerine, 1892; Fasanaro et al., 1990). This association suggests that similar or contiguous brain regions, including the VOTC, are involved in the visual processing of both types of symbols.

On the other hand, a few cases of clear-cut dissociations have also been documented. Particularly informative is the case of patient PKC, a professional musician and music proof-reader who, due to a stroke in her left lateral occipital cortex (LOC) became unable to read a single note, while all other musical symbols, like clefs or accidentals, were fully spared, as were words and numbers (Cappelletti et al., 2000). This observation reveals distinct brain specialization for words vs. music, but also for notes vs. other musical symbols, two contrasts which are at the core of the current study. It also points to a potential involvement of the LOC in written music perception. More dorsal occipitoparietal regions, including the intraparietal sulcus (IPS) or superior parietal lobule, may also contribute to written music perception, as suggested by the case of a professional trombonist who, following a stroke, was at least transiently unable to distinguish the alto and tenor clefs, to understand the meaning of sharp and flat signs, and to grasp the relative position of notes (Kawamura et al., 2000).

This pattern of association and dissociation fits overall with functional imaging data. Mongelli et al. (2017), using a simple one-back task, found larger activation for classical piano music scores than for other classes of images in the bilateral VOTC, LOC, and IPS. The VOTC activation, which was the focus of this study, largely overlapped with word-induced activation, however with slightly but significantly different peak coordinates. This study was thus suggestive of a word-music dissociation, but did not distinguish the contribution of the different musical features or symbol types. A few studies also using simple tasks accessible to musicians and controls, are suggestive of distinct activations for words and musical notation in the occipitotemporal cortex (Wong & Gauthier, 2010), but this evidence is arguable (Muayqil et al., 2015), and the music-word contrast often lacks statistical support. Concerning the dissociation of melody and rhythm, (Bengtsson & Ullén, 2006) found that, during a sight-reading task, melodic structure activated the calcarine cortex and rhythmic structure the right VOT and lateral occipital regions (see also Stewart, 2005a).

### 1.3. Aims of the present study

In the present study, we used the high-resolution imaging of the 7-Tesla fMRI to study cortical specialization for music reading. Therefore, we carried out both macroscopic group-level analyses to examine global patterns of activation associated with specific stimuli, as well as more fine-grained individual-level analyses to examine subtle differences in the response of certain regions. We addressed the following questions.

First, are there distinct patterns of cortical specialization for words and music, focusing on the visual cortex? Given the data reviewed before, first, we predicted music notation specific activation in the LOC and IPS and, second, we assessed whether high-resolution imaging would reveal separable cortical patches underlying the macroscopic overlap of words and music in the VOTC.

Second, within the domain of music notation, are there distinct macroscopic and voxel-scale patterns of specialization for notes as compared to other musical symbols such as clefs or accidentals? The core function of notes is to convey melodic information through their spatial positions on the staff, whereas clefs and accidentals are distinguished by their shape. Therefore we predicted that notes would preferentially engage dorsal visual areas associated with spatial processing (the "where" pathway), while the recognition of other symbols would rely on ventral areas associated with object identification (the "what" pathway) (Mishkin et al., 1983).

Third, are distinct visual regions sensitive to melodic and rhythmic complexity, the two core dimensions of musical structure?

Fourth, what is the influence of musical expertise on cortical specialization? By analogy with the well-documented effect of literacy on the development and sharpening of the VWFA (Baker et al., 2007; Dehaene et al., 2010; Dehaene-Lambertz et al., 2018), we predicted that expertise in music reading would enhance the specialization of the visual cortex for musical symbols.

To address these questions, we presented expert musicians and musically illiterate participants with visual musical fragments, with or without rhythmic and melodic structure, with other musical symbols (clefs and accidentals), written words, and matched low-level control stimuli. In order to focus on visual processing and to minimize the engagement of higher-level musical or linguistic processing, both expert and naïve participants performed a simple odd-ball visual detection task that did not explicitly require them to read or interpret the stimuli. This design allowed us to emphasize stimulus-driven visual responses, while controlling for task-related top-down influences.

## 2. Method

### 2.1. Participants

Seventeen musicians (8M/9F) and 19 controls (9M/10F) were recruited in Montréal. All participants were right-handed (Edinburg Handedness Inventory, (Oldfield, 1971)), had normal or corrected-to-normal vision and hearing, and had no cognitive neurodevelopmental disorders. For all participants, English was either their mother tongue, or had been acquired before the age of 6, resulting in high proficiency in spoken and written ability. Musicians and non-musicians were matched for age (musicians: *M* = 25.0 years, *SD* = 4.4; control: *M* = 24.7 years, *SD* = 5.0), educational level, and age of English reading acquisition (musicians: *M* = 4.2 years, *SD* = 1.6; control: *M* = 5.2 years, *SD* = 1.8). The musicians were professional musicians or high-level music students (music bachelor level). All of them already had worked as professional musicians, and self-reported a score of at least 4/6 to the question ’How would you rate your ability to read music?’. They took a music reading test consisting in reading aloud a single musical line in treble clef, with notes range from A one ledger line above to C one ledger line below the staff, and no repeated notes or adjacent diatonic notes. The test showed that they read an average of 115.3 notes per minute (*SD* = 33.0), with an average 0.4% error rate (*SD* = 0.6%). They played various instruments (strings, woodwinds, keyboard instruments, orchestral percussion and voice). They all played classical music, plus various types of other musical styles. They started learning to read music on average 2.9 years after words (*M* = 7.2 years, *SD*= 3.4). The musical literacy of controls was assessed by asking them to name musical symbols including clefs (treble, bass and alto clefs), four non consecutive notes, accidentals (sharp, flat and natural), and to order 4 notes from the shortest to the longest (semibreve, half, quarter and eighth). Controls were overall unable to perform the test, beyond the occasional identification of an isolated symbol.

All subjects were naive about the aims of the study. This experiment was approved by the local ethical committee (ethical committee from Faculty of Medicine and Health Sciences of McGill University). Informed consent was obtained from all participants for being included in the study.

### 2.2. Stimuli

The experiment comprised 9 conditions: Words, scrambled Words, 4 types of Notes (with/without melody x with/without rhythm), scrambled Notes, Signatures, and scrambled Signatures. Each category included 24 different stimuli, except Signatures and scrambled Signatures, which included 12 stimuli. Words were 4 to 7 letters long English words, selected from the Elexicon (elexicon.wustl.edu), with a high frequency (Freq_HAL > 840) and a neutral emotional valence (4.5 to 5.5 /10). They were displayed in Arial font. Note stimuli consisted of single-staff measures with 3, 4, 6 or 8 notes. They were created as 24 sets of 4 stimuli. The 4 stimuli in a set shared the same number of notes, had one note in common, and differed following a crossed design with/without melodic structure x with/without rhythmic structure (Figure 1a). Melodies could range from one ledger line above to one ledger line below the staff. No more than three adjacent diatonic notes proceeded. The neutral rhythms consisted of quarter notes for the 3- and 4-note stimuli, and eighth notes grouped in pairs for the 6-note stimuli, and grouped in sets of four for the 8-note stimuli. The stimuli with a rhythmic structure were created using half notes, quarter notes, eighth notes, sixteenth notes, and dotted quarter notes and eighth notes. Signature stimuli consisted in single-staff measures with a clef (treble, bass or C clef), and 1 to 4 sharps. Flat symbols and numbers were excluded as they consist of alphanumeric characters. The musical stimuli were created with Musescore 4. To create scrambled Words stimuli, all Words stimuli were up-down and right-left flipped, divided in 10 x 12 pixels rectangular pieces, which were mixed randomly (Figure 1a). The same procedure was applied for scrambled Notes (based on 6 stimuli from each of the 4 types of Notes) and for scrambled Signatures. All stimuli were 310 x 310 pixels images, black on a light gray background, subtending an horizontal visual angle of ∼11°.

**Figure 1:**
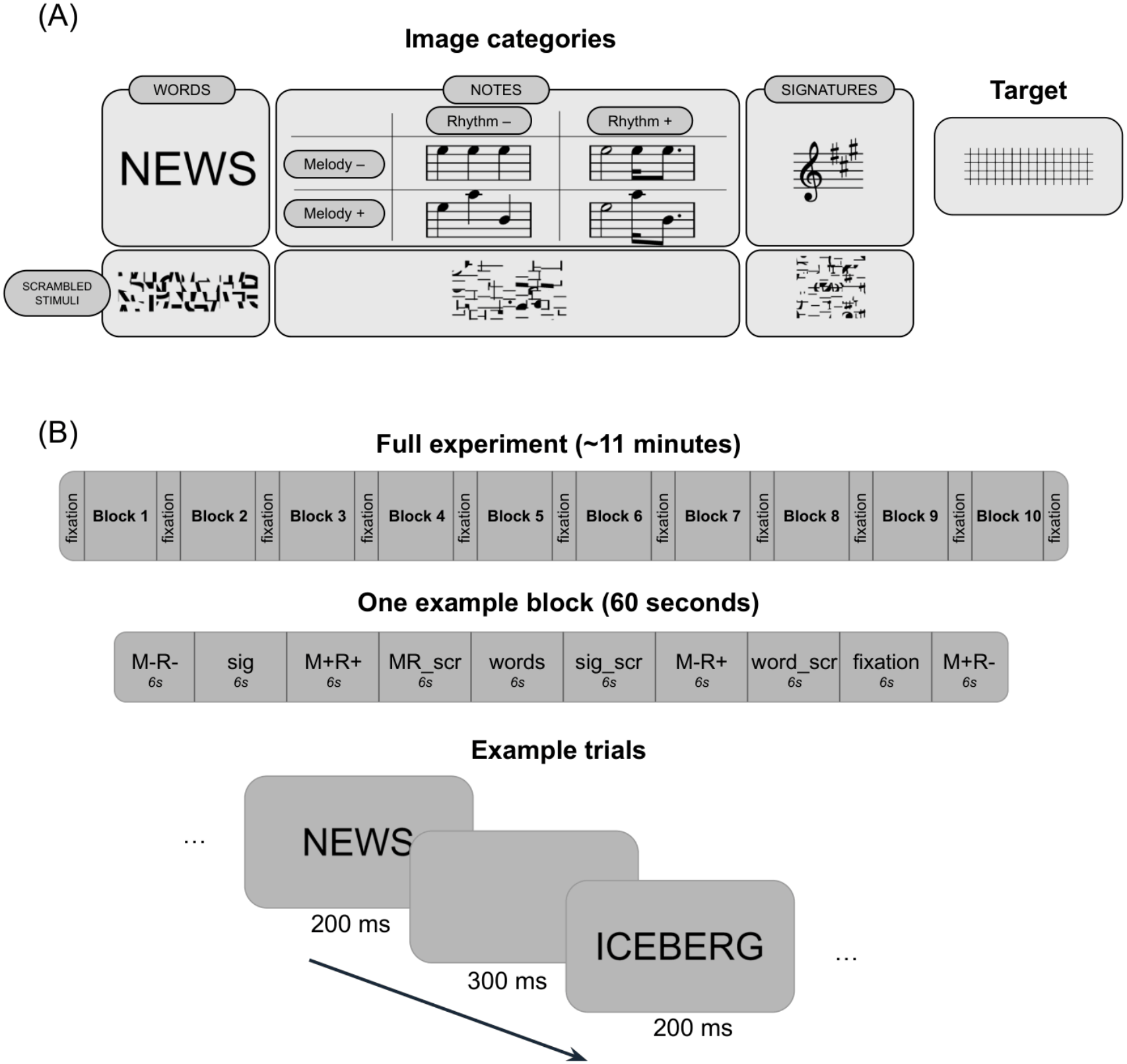
Experimental design. (A) The experiment comprised 9 conditions: Words, scrambled Words, 4 types of Notes (with/without melody x with/without rhythm), scrambled Notes, Signatures, and scrambled Signatures. Participants were instructed to respond to an occasional target grid image. (B) The experiment comprised 10 blocks separated by fixation periods. Each block consisted of 10 miniblocks, one per condition plus one of fixation. Images were displayed for 200 ms, followed by a 300 ms blank.

### 2.3. Experimental design

Participants were presented with 10 stimulation blocks. Each block comprised 9 miniblocks, one per condition, in pseudo-random order. Each miniblock comprised 12 trials from the same condition. On each trial, a stimulus was displayed for 200 ms, followed by a 300 ms blank. There were 6 s rest periods with fixation on the cross before each block and after the last block. Moreover, one 6 s of fixation was included in each block (Figure 1b). Participants were instructed to fixate the center of the screen throughout the experiment, and to press a button with their right index finger whenever they detected a target grid image (Figure 1a), which, in half of miniblocks, replaced one stimulus. The experiment was programmed with PsychoPy Builder.

### 2.4. MRI acquisition and preprocessing

#### Acquisition

We used a 7-T MRI (Siemens Magnetom) with a 32-channel head coil. Functional MRI data were acquired using a multiband echo planar imaging sequence sensitive to blood oxygen level-dependent (BOLD) contrast (TR = 1500 ms; TE = 24 ms; flip angle = 45°; 1.5 mm isotropic voxels; FoV = 207 mm x 207 mm; GRAPPA with acceleration factor 2; phase partial Fourier = 7/8; fieldmap correction). 466 volumes were acquired, and a fieldmap scan was acquired for EPI distortion correction. Structural images were acquired with an MP2RAGE T1 protocol, with 0.7 mm isotropic resolution (TR = 5000 ms; TE = 2.92 ms; TI1 = 900 ms; TI2 = 2750 ms; flip angle = 4°; FoV = 240 mm x 240 mm).

#### Preprocessing

The data were converted in a BIDS structure (BIDScoin 4.3.3), and anonymized (BIDSonym 0.0.4). The preprocessing was made with fmriprep 24.0.1 (auto anatomical registration; dof = 0; freesurfer license 7.4.1). The susceptibility distortion correction was made with a fieldmap-based phase-difference map, and the functional and structural images were fit in MNI152NLin2009cAsym space with a non-linear registration using fmriprep tools.

### 2.5. Statistical analysis

#### First-level GLM

Analyses were performed using the nilearn 0.11.1, nibabel 5.3.2, scipy 1.13.1, numpy 2.0.2, and pandas 2.2.3 toolboxes. Each participant’s functional data were entered in a GLM model including 9 regressors for experimental conditions, one for button presses, plus 6 regressors for movement, and regressors for nuisance covariates generated by fmriprep, including CSF and white matter correction. The analysis was carried out in the intersection of an anatomical brain mask and a functional mask of the 60% voxels with the higher mean signal. For each subject, we computed the contrasts of each condition minus baseline.

#### Group-level analyses

Individual contrast images were smoothed with an isotropic Gaussian filter (6 mm FWHM) and entered in a second-level flexible factorial design (SPM12 software), with subject as random factor, group as between-subjects factor and conditions as within-subjects factor. The statistical threshold was set to *p* < .001 voxel-wise, and to *p* < .05 for cluster extent, FDR-corrected for multiple comparisons across the whole brain.

#### Individual analyses

Contrast images were smoothed with an isotropic Gaussian filter (2 mm FWHM). To identify significantly activated voxels, we used an uncorrected voxelwise threshold of *p* < .001 and a cluster-size threshold of 5 voxels. Those maps were used in two ways. First, they were binarized, added, and thresholded (n > 2) in order to display the overall extent of individual activations. Second, they allowed us to count, in each of the regions of interest (ROIs), the voxels with relevant functional characteristics. The statistical analyses used the R software (packages: lme4, lmerTest, emmeans, dplyr, car, DHARMa, readr).

#### ROI definition

We created broad anatomical ROIs (left and right VOTC, LOC, and IPS) covering the visual cortex. THe left ROIs were created by combining regions from the Julich atlas (Amunts et al., 2020). The VOTC ROI included regions FG1 to 4. The LOC ROI included regions 4lp, 4la, and 5. The IPS ROI included hIP1 to 8, hPO1, and 7A. The posterior occipital ROI (POC) used in some analyses included regions Oc1, Oc2, Oc3d, Oc3v, Oc4d, Oc4v, and Oc6. The ROIs were smoothed (6 mm FWHM), thresholded (> 0.25), manually corrected, and resliced to match functional images. Right-hemispheric ROIs were created by roughly flipping left-hemispheric ROIs through inversion of their X coordinates, and then applying a normalization matrix created by normalizing the flipped T1 brain image to the original T1.

## 3. Results

We presented expert musicians and musically illiterate participants with printed musical fragments, with or without rhythmic and melodic structure, with other musical symbols (clefs and accidentals), written Words, and matched low-level control stimuli, while participants performed a simple odd-ball visual detection task.

In the following analyses of fMRI results, we distinguish three terms for qualifying activation profiles: (i) A *sensitive* region or voxel is more activated by a given type of symbols than by the matched scrambled controls. (ii) A region or voxel with a *preference* for symbols A over symbols B is more activated by A than by B, after subtraction from A and B of their respective scrambled controls. (iii) Finally, an area or voxel *selective* for symbols A has a preference for A over both B and C.

### 3.1. Behavioral results

Two musicians underwent the experimental session without performing the oddball task. Because their attention to the visual stimuli was verified to be sustained throughout the session, their data were retained for the neuroimaging analyses reported below.

Overall, participants made 97.8% hit, had a mean RT of 517 ms (*SD* = 54 ms) and made 0.09% false alarm (FA). Musicians tend to be better and faster at detecting the target and have fewer FA than the control group (musicians: hit = 98.8%, RT = 512 ms, FA = 0.06%; controls: hit = 97.1%, RT = 521 ms, FA = 0.11%). However, these differences between group are not significant (hits: Mann-Whitney *U* = 99.5, *p* = .107; RT: *U* = 165.0, *p* = .451; FA: *U* = 178.0, *p* = .184).

### 3.2. Group-level analysis

#### 3.2.1. Sensitivity to different types of symbols

We first identified regions activated by the 3 types of symbols, while subtracting activations related to low-level visual features. To this end, we contrasted each of three categories of symbols (Words, Notes, Signature) with their respective scrambled versions. For each type of symbol, we report the average activation over both groups, and the differences between groups.

The contrast of Words > scrambled Words activated the VWFA in the left VOTC (MNI -45 -47 -17; *Z* > 8), extending between about MNI Y = -80 and -30, plus the usual left-predominant fronto-temporo-parietal reading network, and the bilateral IPS (Figure 2, **Erreur ! Source du renvoi introuvable.** in Supplementary). Groups differed only in the VWFA, where activation was higher in controls than in musicians (MNI -45 -51 -17; *Z* = 4.62).

**Figure 2:**
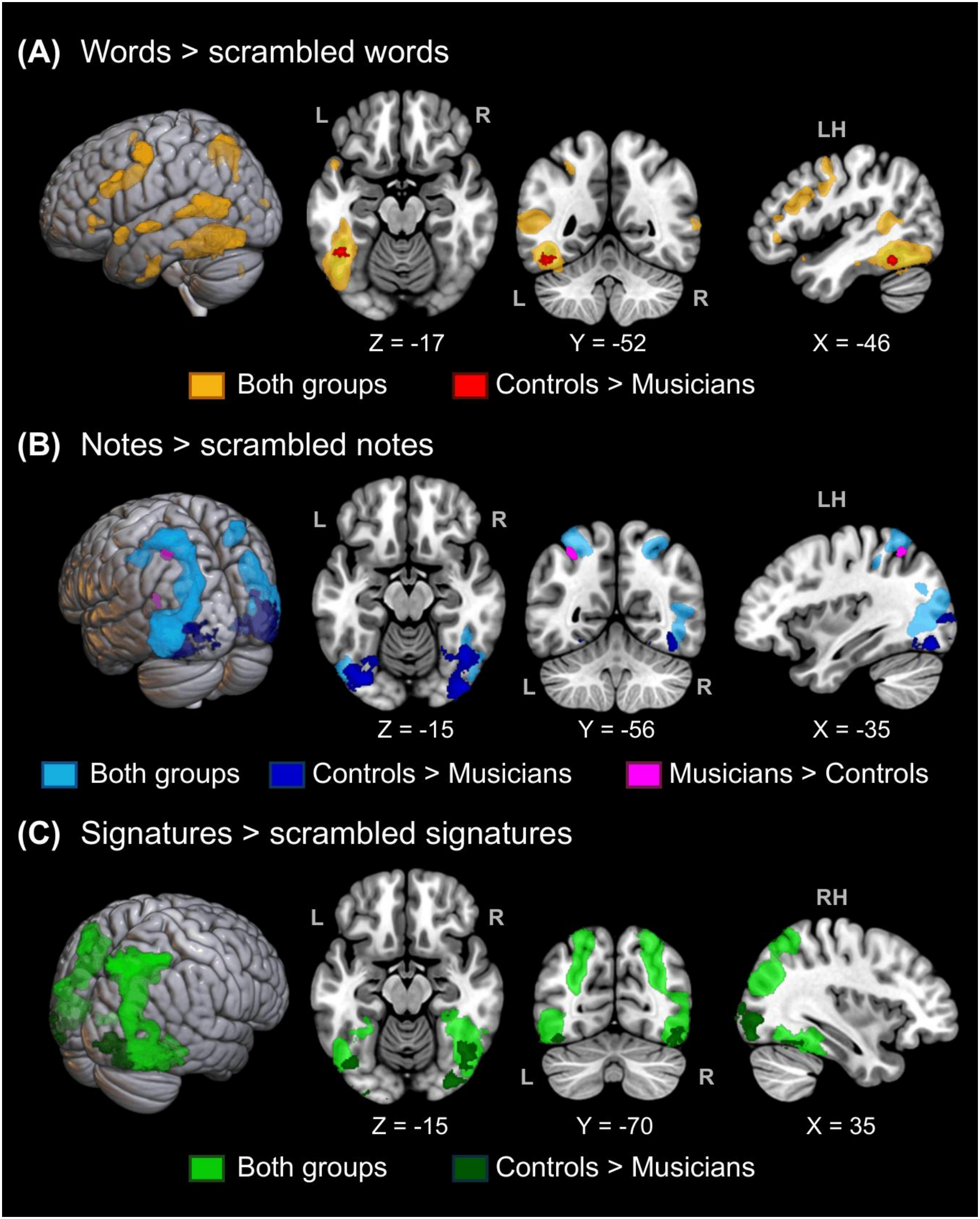
Group-level activation by the three types of symbols relative to their respective scrambled control stimuli. (A) Activation by Words in all participants (yellow), and in controls minus musicians (red). (B) Activation by Notes in all participants (light blue), in controls minus musicians (dark blue), and in musicians minus controls (purple). (C) Activation by Signatures in all participants (light green), and in controls minus musicians (dark green).

The contrast of Notes > scrambled Notes activated the bilateral lateral occipital cortex (LOC; left: MNI -50 -80 -2; *Z* > 8; right: MNI 47 -78 -5; *Z* > 8), and the bilateral IPS (left: MNI -26 -72 29; *Z* > 8; right: MNI 24 -60 57; *Z* = 6.60) (Figure 2, **Erreur ! Source du renvoi introuvable.** in Supplementary). Activation was stronger in musicians than controls in the left IPS (MNI -33 -59 53; *Z* = 4.34) and the left posterior thalamus (MNI -20 -26 9; *Z* = 4.65). Conversely, activation was stronger in controls than musicians in the bilateral occipital cortex posterior to Y = -50 (left: MNI -27 -68 -11; *Z* = 5.85; right: MNI 38 -90 -14; *Z* = 6.14).

The activation by Signatures > scrambled Signatures activated the bilateral VOTC, more extensively in the right hemisphere (left: MNI -47 -68 -6; Z = 6.31; right: MNI 48 -74 -9; *Z* > 8), and overlapping in the left hemisphere with the VWFA. This activation extended to the bilateral LOC where it overlapped with activation by Notes. Finally, Signatures activated the bilateral IPS (left: MNI -23 -66 54; *Z* = 5.97; right: MNI 28 -72 52; *Z* = 6.88). Thus, Signatures shared features of Words (activation of the VWFA) and of Notes (activation of the LOC), while showing specific features (activation of the right VOTC). Like for Notes, activation was stronger in controls than musicians in the bilateral occipital cortex posterior to Y = -50 (Figure 2, **Erreur ! Source du renvoi introuvable.** in Supplementary). There was no activation stronger in musicians than in controls, except for a left IPS cluster somewhat below the threshold for cluster extent (MNI -18 -70 36; *Z* = 4.25; 82 voxels).

##### Summary

The VOTC was activated by Words and Signatures, with strict left lateralization for Words centered on the VWFA, and right predominance for Signatures. The bilateral LOC was activated by both Notes and Signatures. Finally, the bilateral IPS was activated by all types of symbols – again mostly by Notes and Signatures. We found weaker activation in musicians than in controls in the occipital cortex by Notes and by Signatures, and in the VWFA by Words. There was stronger activation in musicians than in controls only in the left IPS when viewing Notes. There was thus both distinct activation topography, and substantial overlap between types of symbols. Such overlap will be further considered with high-resolution individual analyses.

#### 3.2.2. Preference for different types of symbols

We then looked for regions with a significant preference for some symbols over others. For instance, to assess the preference for Words over Notes, we computed the contrast [(Words - scrambled Words) - (Notes - scrambled Notes)], masking inclusively by the contrast of (Words - scrambled Words) at a voxelwise threshold of *p* < .001 (Figure 3, **Erreur ! Source du renvoi introuvable.** in Supplementary), also testing conjunctions of such contrasts.

**Figure 3:**
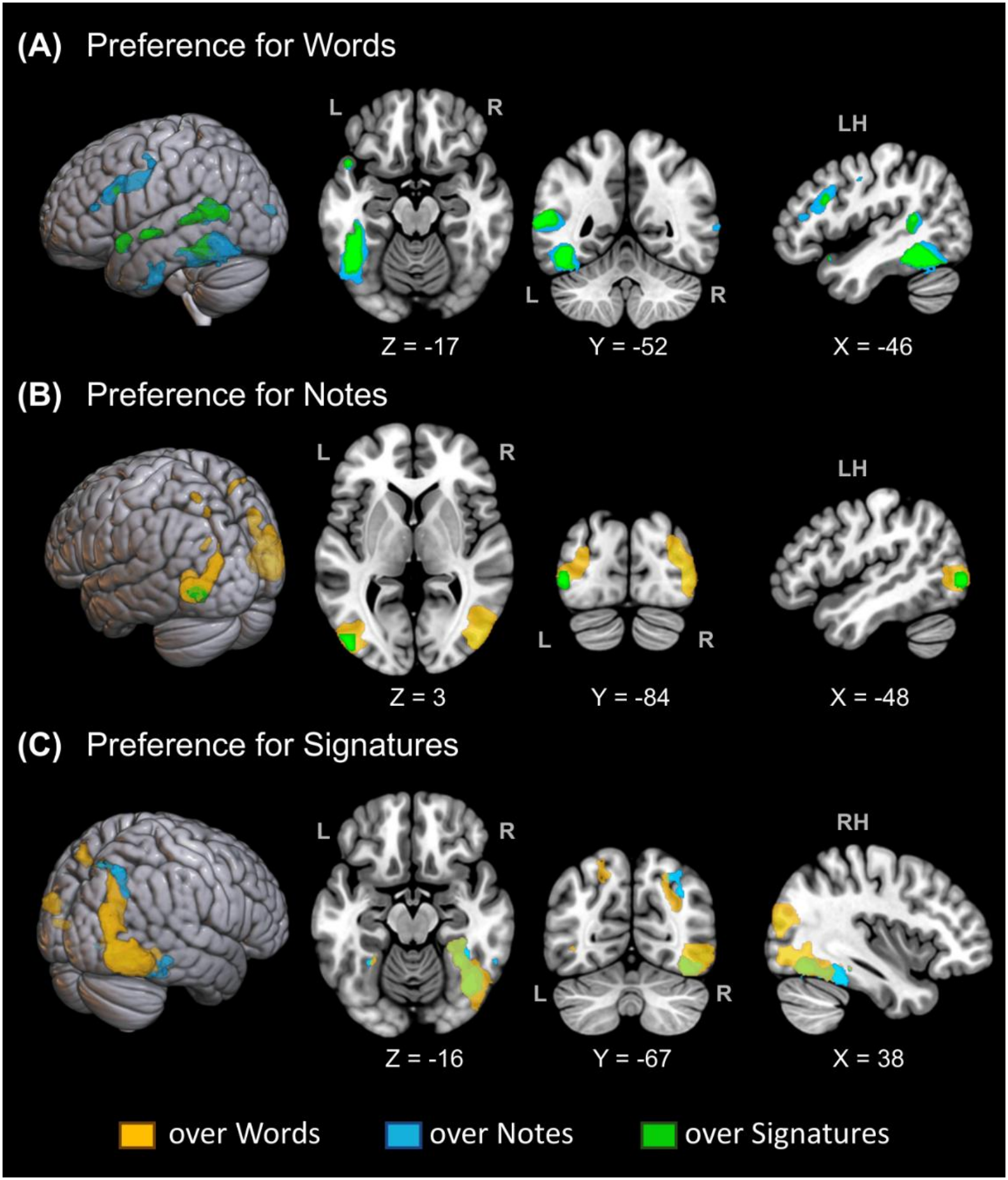
Group-level pairwise preference between types of symbols over others, after subtraction of their respective control conditions, in all participants. (A) Preference for Words over Notes (blue), and Words over Signatures (green). (B) Preference for Notes over Words (yellow), and Notex over Signatures (green). (C) Preference for Signatures over Words (yellow), and Signatures over Notes (blue).

In the average of both groups, there was preference for Words over both Notes and Signatures in the VWFA (MNI -45 -47 -17; *Z* ≥ 7.01), and in the whole left-hemispheric fronto-temporal reading network. There was preference for Notes over both Words and Signatures in the left LOC (MNI -48 -83 0; *Z* = 4.62), plus preference over only Words in the right LOC and bilateral IPS. Finally, there was preference for Signatures over both Notes and Words in the right VOTC (MNI 33 -47 -18; *Z* = 5.52; extending between about Y = -75 to -35), and in the right IPS (MNI 18 -81 56; *Z* = 4.12). There was also preference for Signatures over Words only in the bilateral LOC and the left IPS. None of those contrasts differed significantly between groups.

##### Summary

Words were preferred in reading- and language-related areas, and disfavored in the bilateral LOC and IPS. The left LOC preferred Notes over Signatures, and the Right IPS Signatures over Notes. The right VOTC had a striking preference for Signatures over both Words and Notes. Thus, each type of symbol had at least one region showing preference over the other two types of symbols: the VWFA for Words, the left LOC for Notes, the right VOTC and IPS for Signatures.

#### 3.2.3. Sensitivity to melodic and rhythmic structure

We first contrasted Notes with minus without melodic structure (Figure 4, **Erreur ! Source du renvoi introuvable.** in Supplementary). On average over both groups, we found bilateral activation in the LOC and posterior occipital cortex, plus sparse activation in the left-hemispheric FEF, posterior cingulate gyrus, orbitofrontal cortex and inferior frontal sulcus. Sensitivity to melody was larger in musicians than controls in the bilateral IPS.

**Figure 4:**
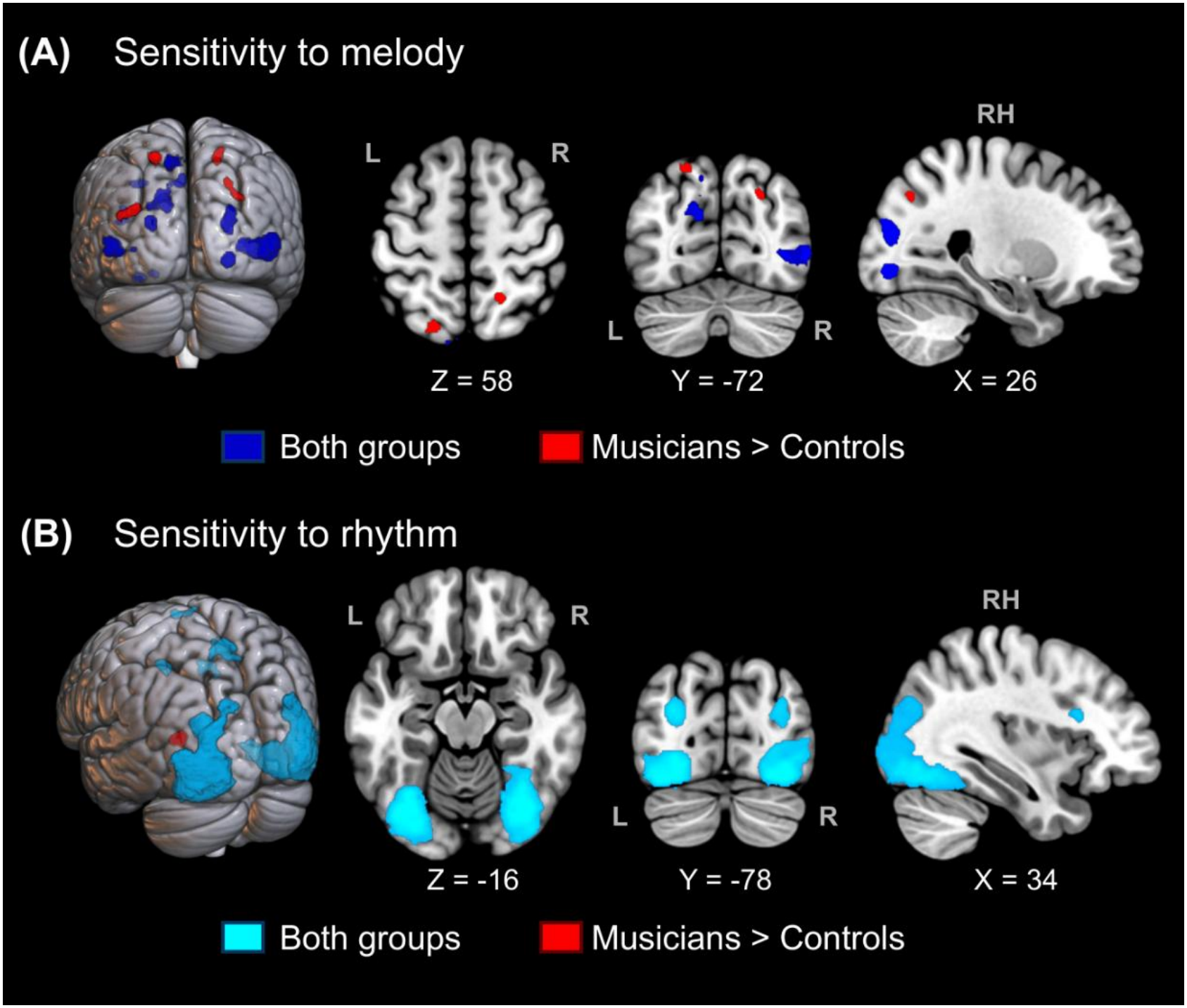
Group-level sensitivity to melody and rhythm. (A) Group-level sensitivity to melody (Notes with minus without melodic structure), in all participants (dark blue), and in musicians minus controls (red). (B) Group-level sensitivity to rhythm (Notes with vs. without rhythmic structure), in all participants (light blue), and in musicians minus controls (red).

We similarly contrasted Notes with minus without rhythmic structure (Figure 4, **Erreur ! Source du renvoi introuvable.** in Supplementary). On average over both groups, we found massive bilateral occipital activation, including the inferior IPS, LOC, ventral and posterior occipital cortices, plus small foci in the right inferior frontal sulcus, precuneus, superior frontal gyrus. Sensitivity to rhythm was larger in musicians than controls only in the left posterior thalamus.

##### Summary

There was sensitivity to melodic and rhythmic structure mostly in lateral, ventral and posterior occipital regions, extending into the inferior IPS, irrespective of musical expertise. Moreover, sensitivity to melody was increased in musicians in the bilateral IPS.

### 3.3. Individual analyses

#### 3.3.1. Extent and variability of individual activations

Group analyses only show activations which are best aligned and most reproducible across participants, and disregard the individual variability in activation topography. To access such information, we overlapped individual activation maps for the contrasts of each type of symbol minus its scrambled control condition (Figure 5**Erreur** **! Source du renvoi introuvable.**). Those maps showed that individual activations extended beyond areas significantly activated in group analyses, mostly in their immediate vicinity, but sometimes in distinct regions.

**Figure 5:**
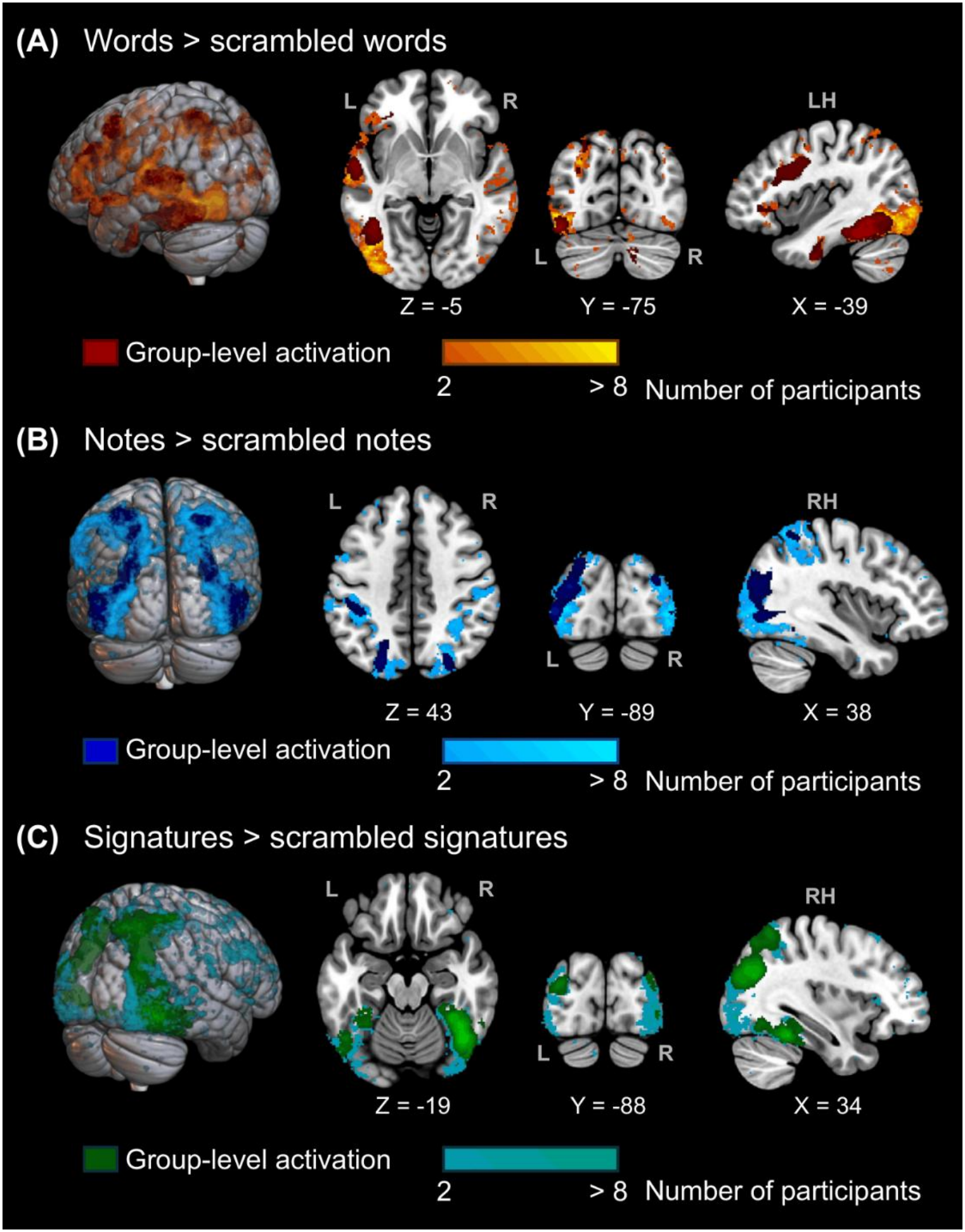
Significant individual activations extended beyond group-level activation. Dark colors: Group-level activation for the different types of symbols relative to their respective scrambled controls. Light colors: Map of the number of participants with significant activation (N > 2). (A) Words. (B) Notes. (C) Signatures.

Informed by this finding, we carried out individual analyses beyond the boundaries of group-level activations. We first divided the high-level visual cortices into 6 broad anatomically-defined regions of interest (ROI) covering the extent of individual activations by symbols minus scrambled controls: the left and right VOTC, LOC, and IPS (see Method and Figure 6a). Within each ROI, we then counted voxels with relevant functional contrasts, and characterized their activation features and topography.

**Figure 6:**
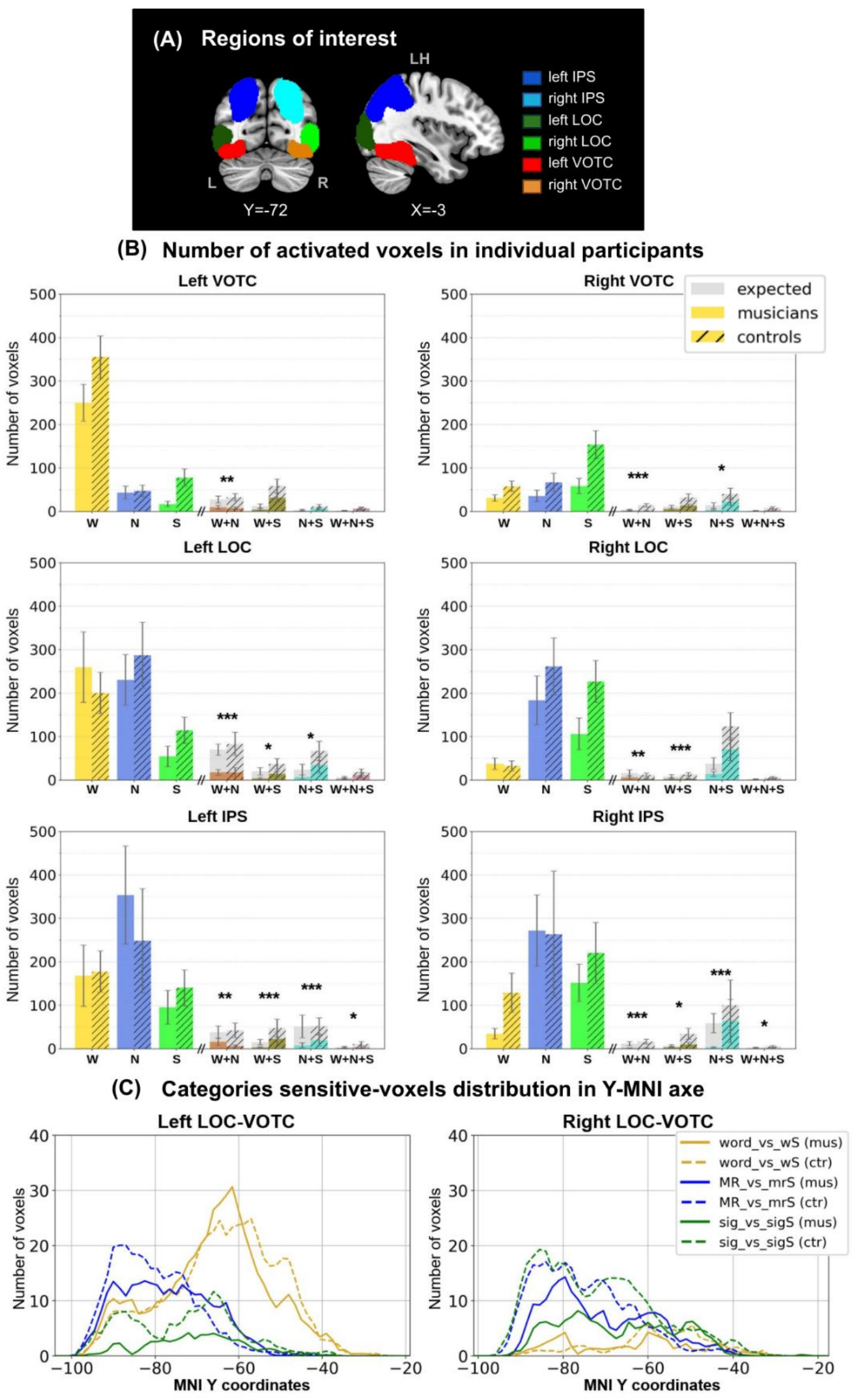
Individual voxel-level sensitivity. (A) Anatomically defined regions of interest (ROI). (B) In each ROI, bars represent the number of activated voxels, averaged across participants. In each pair, the solid bar represents musicians and the hatched bar represents controls. The first 3 pairs of bars represent activation by Words (yellow), Notes (blue), and Signatures (green), relative to their respective scrambled controls. The next 4 pairs of bars represent voxels activated by more than one type of symbols.Light grey bars show the number of voxels predicted under the hypothesis of independence of sensitivity to the different types of symbols. Stars indicate the significance of the difference between predicted and observed numbers (* : *p* < .05; ** : *p* < .01; *** : *p* < .001).

By default, the following results concern the pooled musicians and controls. Group comparisons and analyses restricted to one group are explicitly indicated.

#### 3.3.2. Activation by symbols relative to scrambled controls

In group analyses, we found substantial overlap between sensitivity to different types of symbols. For instance, overlapping IPS and LOC regions were sensitive to both Notes and Signatures, and the left VOTC was sensitive to both Words and Signatures. Due to the spatial blurring incurred by averaging across participants, only individual analyses allow to determine whether such macroscopic overlap reflects results from voxels sensitive to several symbol types, from the intermixing of symbol-specific voxels, or both.

For each ROI and participant, we counted the voxels sensitive to Words, Notes, or Signatures, that is more activated by symbols than by their scrambled controls (voxelwise *p* < .001, minimum cluster size: 5 voxels), or jointly sensitive to several types of symbols (e.g. Notes AND Words). The following analyses consider only voxels sensitive to at least one type of symbol.

We carried out a negative binomial GLMM with factors group, type of symbol, bilateral ROI, hemisphere, and subject as random factor. There was an overall tendency for fewer sensitive voxels in musicians than controls (*χ²*(1) = 3.53, *p* = .060), with no significant interaction with other factors.

The distribution of voxels sensitive to the 3 types of symbols differed across ROIs (interaction: *χ²*(4) = 10.45; *p* = .033), matching the pattern of group-level analyses (Figure 6b): Word-sensitive voxels were mostly present in the left-hemispheric ROIs, Notes and Signatures in the bilateral LOC and IPS, plus a noteworthy activation of the right VOTC by Signatures. There was a significant leftward asymmetry for Words in the 3 ROIs (all *p* ≤ .032, FDR corrected for 9 comparisons), rightward asymmetry for Signatures in the LOC and VOTC (*p* ≤ .048, FDR corrected for 9 comparisons), and no asymmetry for Notes.

To better view the distribution of sensitive voxels along the rostro-caudal axis of the temporal cortex, we plotted the number of sensitive voxels as a function of their Y coordinate, pooling the LOC and VOTC. In the left hemisphere, we observed an overlap of the 3 types of symbols posterior to about Y = -60, with a massive predominance of Words between about Y = -70 and Y = -40 (Figure 6c).

##### Summary

Consistent with the group analyses, individual counting of sensitive voxels for each category revealed left predominance for Words, right predominance for Signatures, and no asymmetry for Notes. Musicians tended to activate fewer voxels than controls.

#### 3.3.3. Mutual exclusivity of symbol types

In all ROIs and in both groups, a large majority of voxels were sensitive to only one type of symbol (from 87% to 98% across ROIs x groups). There was no significant group difference (*χ²*(1) = 1.94; *p* = .164 with a GLMM with binomial distribution). Thus, individual activation maps showed fine-grained spatial dissociations. For instance, Figure 7 **Erreur ! Source du renvoi introuvable.** shows that, in Subject #5, the bilateral IPS activation by Notes was located deeper in the sulcus than activation by Signatures.

**Figure 7:**
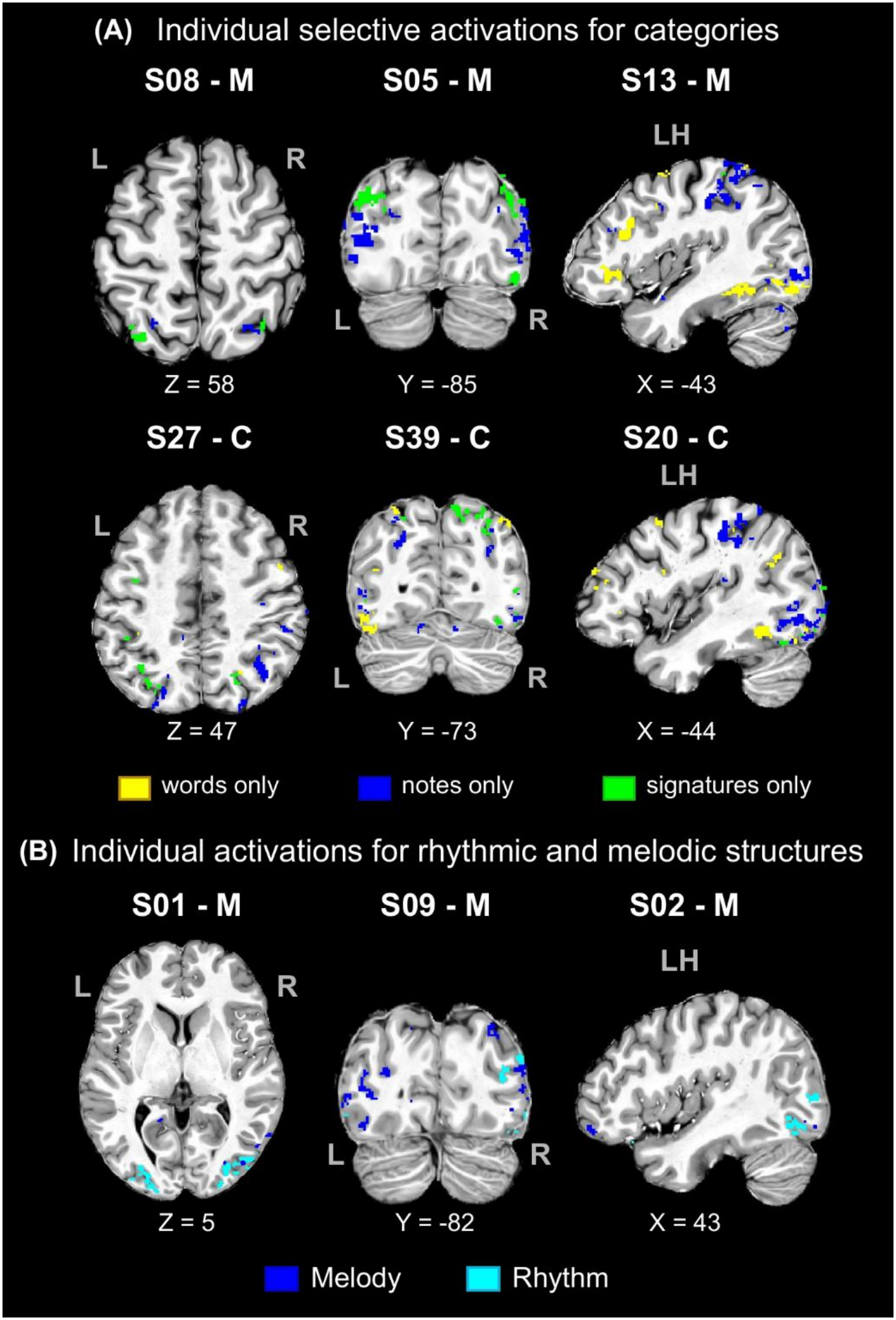
Examples of individual activations. Those examples illustrate the high degree of voxel-level specialization. (A) Distinct individual voxels activated by Words only (yellow), Notes only (blue), and Signatures only (green) in 3 musicians (first row) and 3 controls (second row). (B) Distinct individual voxels activated by melody (dark blue), and by rhythm (light blue) in three musicians.

The small observed proportion of jointly sensitive voxels might simply result from independent probabilities of being sensitive, e.g., to Words and to Notes. Alternatively, there may be some mutual exclusivity which would lead to an “avoidance” of such joint sensitivity.

To assess this hypothesis, we computed the number of jointly sensitive voxels predicted under the hypothesis of independence. For instance, the predicted number of voxels jointly sensitive to Words and Notes would simply be the number of voxels in the ROI x the proportion of voxels sensitive to Words x the proportion of voxels sensitive to Notes. We compared the observed and predicted numbers using a GLMM with a negative binomial distribution with factors group, type of symbol, bilateral ROI, hemisphere, and subject as a random factor. As a main effect, voxels sensitive to combinations of symbols were fewer than expected under the hypothesis of independence (*χ²*(1) = 5.71; *p* = .017), with no significant interaction with other factors, including group. Post-hoc analyses showed that this difference was significant (*p* < .05 FDR corrected for 24 comparisons) in 16 out of 24 combinations of ROI x pairs of symbols (Figure 6**Erreur** **! Source du renvoi introuvable.**).

##### Summary

There was thus mutual exclusivity, such that individual voxels tend not be strongly sensitive to several types of symbols. This suggests that the overlapping activations observed in group analyses resulted at least in part from the blurring of underlying strongly specialized voxels.

#### 3.3.4. Selectivity for different symbols

In group analyses, each type of symbol had at least one selective visual region (the VWFA for Words, the left LOC for Notes, the right VOTC and IPS for Signatures). Such a group-level pattern may in principle result either from the averaging of preference for A over B in some subjects or voxels, and for A over C in others, or from the existence of actual voxels with such strong selectivity in individual participants.

In order to adjudicate between those possibilities, we counted, among voxels sensitive to a given type of symbol, those that were more activated by this symbol than by the other two (after subtraction of scrambled controls; *p* < .001 each). We discarded ROIs x symbols with ≤ 10 sensitive voxels.

Four ROIs contained only one type of strictly selective voxels: the left VOTC contained Words-selective voxels (mean MNI coordinates X = -48.6; Y = -56.5; *Z* = -17.3), the left and right IPS and the right LOC Notes-selective voxels (no lateral predominance for Notes). The left LOC contained both Words-selective (X = -56.1; Y = -68.6; *Z* = -0.2) and Notes-selective (X = -50.7; Y = -78.4; *Z* = 0.8) voxels (Figure 8a). No significant group differences were found in the number of category-specific voxels in any ROI (GLMM with negative binomial, all *p* ≥ .05).

**Figure 8:**
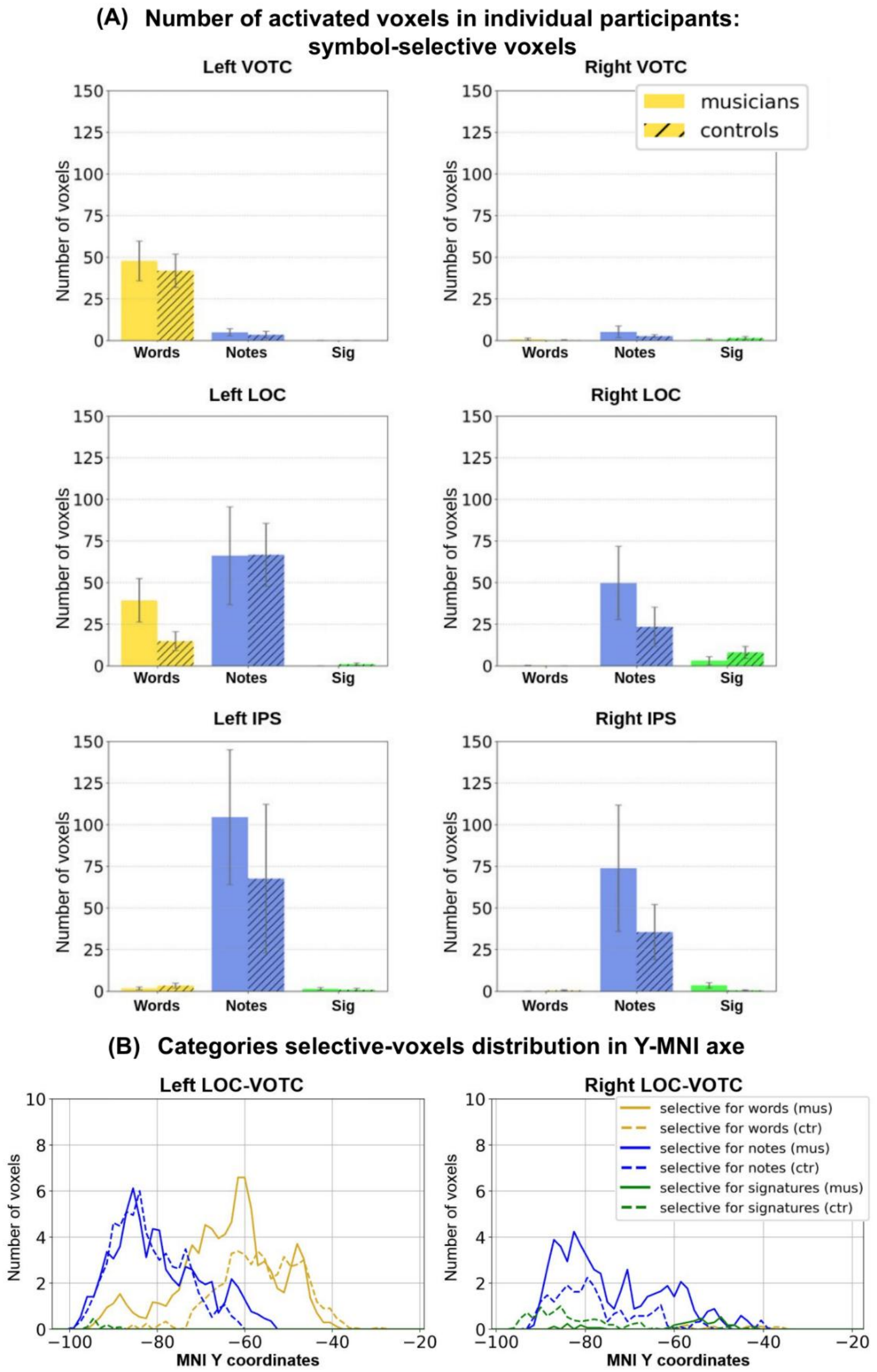
Individual voxel-level selectivity. (A) In each ROI, bars represent the number of activated voxels, averaged across participants. In each pair, the solid bar represents musicians and the hatched bar represents controls. The 3 pairs of bars in each panel represent pairwise preference between types of symbols over others, after subtraction of their respective control conditions: for Words (yellow), Notes (blue), and Signatures (green). (B) Spatial distribution of the selective-voxels for each symbols along the antero-posterior Y axis in the VOTC and LOC regions (yellow: Words, Blue: Notes, green: Signatures), in musicians (solid lines) and controls (dashed lines).

The left LOC was the only ROI harboring two types of selective voxels. As shown in Figure 8, the left LOC contained both many Notes-selective voxels, and the posterior tail of the Words-selective voxels predominantly located in the left VOTC (Figure 8b). Accordingly, combining the left LOC and the left VOTC, within-subjects comparisons showed that, for participants who exhibited such selectivity for both Words and Notes (n = 23), Words-selective voxels were anterior to Notes-selective voxels (*M*_Ywords_ = -62.6; *M*_Ynotes_ = -77.9, mixed ANOVA *F*(1, 21) = 36.87, *p* < .001, with no difference between groups, all *p* ≥ .05).

##### Summary

These results show that the group-level selectivity patterns did not merely reflect the averaging of preferences across subjects or voxels, but rested on the existence, in individual participants, of voxels genuinely selective for a single type of symbol relative to the other two. This was the case for Words in the left VOTC and the left LOC, and for Notes in the bilateral LOC and the bilateral IPS.

#### 3.3.5. Activation by non-preferred symbols

According to the strict definition we used before (*p* < .001), jointly sensitive voxels were few. Still, less stringent criteria could reveal some sharing across Words, Notes, and Signatures. Specifically, group analyses suggested commonalities between Signatures and Words, Signatures and Notes, but much less between Words and Notes, an observation which we can now assess at the level of individual voxels. Thus, for each type of symbol-sensitive voxels as defined before, we computed the average activation value by the other two types of symbols (minus their respective scrambled control).

The results followed the pattern of co-activation observed in group-level analyses. We used a LMM with factors group, bilateral ROI, hemisphere, type of symbol, state of the stimuli (intact or scrambled), and subject as random factor. Words-sensitive voxels had a preference for Signatures over Notes (*t*(678) = 6.22, *p* < .001), Notes sensitive voxels for Signatures over Words (*t*(639) = 5.94, *p* < .001), while Signatures-sensitive voxels had no preference for Notes or Words (*t*(655) = 0.45, *p* = .653).

##### Summary

The strict selection of sensitive-voxels showed strong dissociation between symbol types. The analysis of activation by the non-preferred symbols showed a more nuanced pattern, congruent with the group-level pattern of commonality between Words, Notes and Signatures.

#### 3.3.6. Effects of melodic and rhythmic structure

We identified voxels activated by Notes with minus without melodic structure, and with minus without rhythmic structure (Figure 7 & Figure 9). As individual activations extended more posteriorly than the contrasts studied before, we added a posterior occipital cortical region (POC) (see Method).

**Figure 9:**
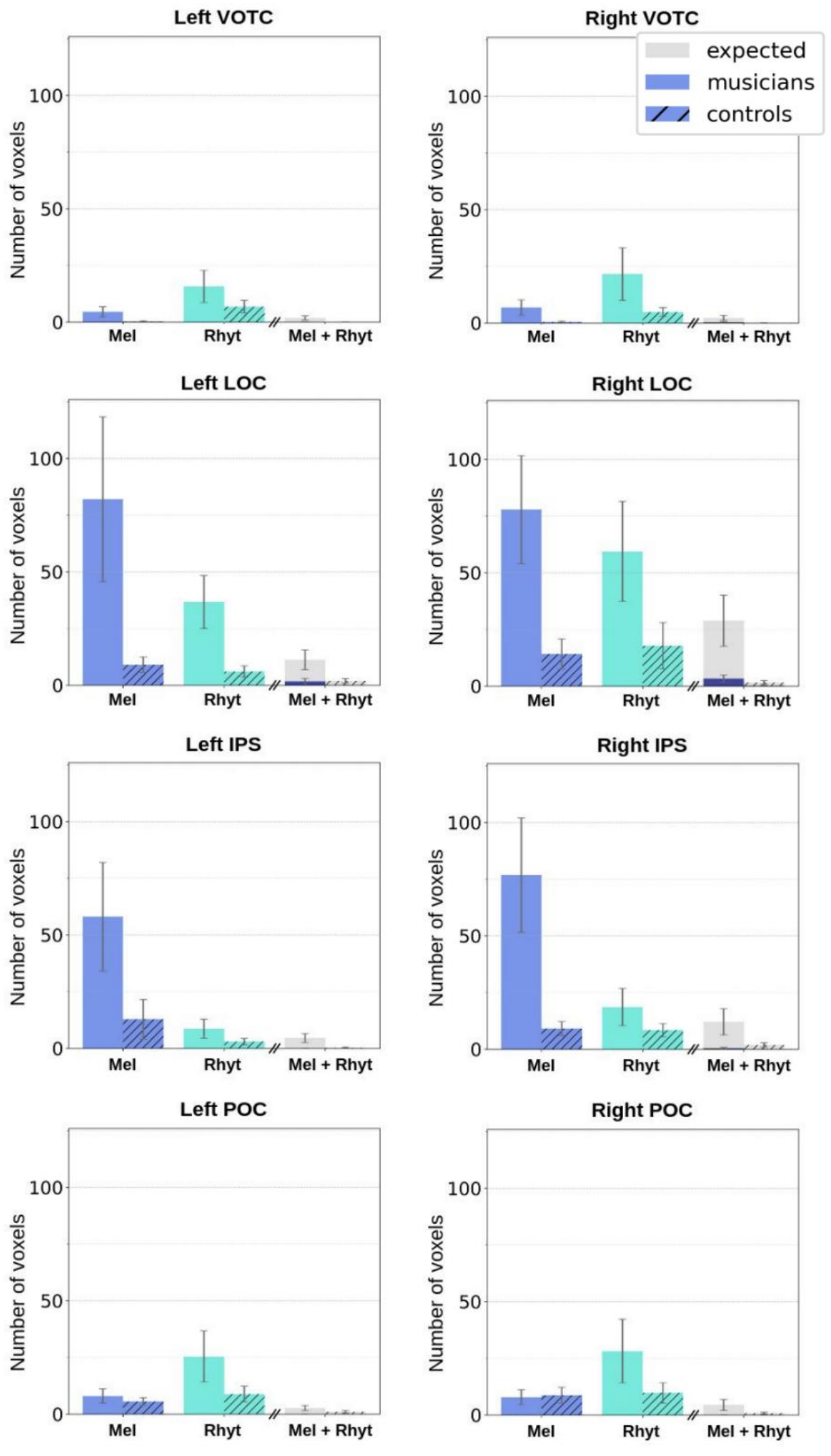
Voxel-level sensitivity to melody and rhythm. In each ROI, average number of voxels sensitive to melody (blue), to rhythm (light blue), and to both factors (dark blue), in musicians (solid bars) and controls (hatched bars). The predicted number of voxels sensitive to both melody and rhythm under the hypothesis of independence is represented by gray bars.

There was a massive group difference for both melody and rhythm, with only a few sensitive voxels in controls, and almost 4 times more voxels in musicians. A GLMM with a negative binomial distribution with factors group, type of structure (melody and rhythm), bilateral ROI, hemisphere, and subject as a random factor, showed a main effect of group (*χ²*(1) = 5.92; *p* = .015) and no significant interaction with ROI. Hence the following description is restricted to musicians. The majority of voxels were located in the IPS and LOC for melody, and in IPS and posterior occipital for rhythm. The distribution of voxels was roughly symmetrical. Importantly, almost no voxels (mean < 1%) showed joint sensitivity to melody and rhythm.

The above analysis was performed over all voxels. The exact same analysis, restricted to voxels sensitive to Notes (i.e. activated by Notes > scrambled Notes), showed much fewer voxels: rhythm-sensitive voxels essentially disappeared (5% remaining voxels), while the number of melody-sensitive voxels was markedly reduced but still substantial (27% remaining voxels). This results from the fact that the effect of rhythm, and to a lesser extent of melody, could be attributed to low-level differences between complex and simple stimuli.

##### Summary

Many voxels sensitive to melody or rhythm were identified in musicians, but only a few in the control group. Sensitive voxels were mostly in the bilateral LOC and IPS for melody, and the bilateral posterior occipital and IPS for rhythm.

## 4. Discussion

In this study, we combined 7-Tesla fMRI with a multi-scale analytic approach to investigate cortical specialization for the visual processing of musical notation, in comparison with written words, in expert musicians and musically naïve participants. The high spatial resolution afforded by 7-Tesla imaging allowed us to resolve fine-grained cortical organization that is invisible at conventional field strengths, and we combined standard group-level analyses with individual-level precision imaging, characterizing individual voxels in terms of their category sensitivity and selectivity, and graded sensitivity to non-preferred stimuli. The combination of both approaches allowed us to determine whether apparent overlap between symbol types reflects genuine shared processing or the intermixing of spatially interleaved but functionally distinct voxels populations. This analytical approach was paired with an experimental design in which notes were manipulated separately from other musical symbols (clefs and accidentals), and melodic and rhythmic structure were varied independently. Moreover, participants performed a simple visual detection task that did not require reading or interpreting the stimuli, allowing musicians and non-musicians to perform the same task equally well.

The results may be summarized as follows: (1) group-level analyses showed distinct specialization patterns for the three types of visual symbols across the ventral and dorsal visual cortex; (2) individual analyses revealed selectivity at the voxel level, such that different types of symbols were less likely than expected by chance to co-activate the same voxels, even in regions where activity to symbols overlapped at the group level; (3) regional and voxel-level specialization also existed between the perception of melody and of rhythm; and (4) musical expertise had a significant but limited impact on activation patterns, most notably on the perception of melody and rhythm.

Before turning to the detailed topography of cortical specialization, we address two more general questions raised by our results. The first concerns the limited impact of musical expertise on the overall pattern of activation. The second concerns the relationship between group-level whole-brain analyses, and individual-level single-voxel characterization, a relationship that must be understood before the localization results themselves can be correctly interpreted.

### 4.1. Effects of musical expertise

The macroscopic pattern of specialization was in many respects similar across expert musicians and musically naïve participants. Musicians and controls showed differences in only some of the group-level analyses and some of the functional or topographic analyses of individual voxels. Those significant differences, which will be discussed later, did not alter the fundamental topographic pattern.

The low-level visual task, combined with the fact that our musical stimuli were not full musical excerpts, and were presented very briefly, likely contributed to limiting the differences between groups. By contrast, previous studies using complex musical sequences (Mongelli et al., 2017) or high-level tasks such as sight-reading (Bengtsson & Ullén, 2006; Schön et al., 2002; Wong & Gauthier, 2010) have reported more substantial expertise effects, particularly in supramodal regions involved in high-level music processing. By minimizing top-down influences on the visual cortex, our design was better positioned to isolate the bottom-up components of cortical specialization.

The relative scarcity of expertise effects implies that the bulk of the activation by musical symbols cannot be driven by learned associations between visual symbols and musical meaning, but rather by the perceptual features of the stimuli and the pre-existing functional architecture of the visual cortex. The interaction of those two components of specialization has been better dissected in the field of word reading. Indeed, the location of the VWFA is determined both by the functional (Li et al., 2020) and anatomical (Bouhali et al., 2014) connectivity pattern of the VOTC before reading acquisition, and modulated by reading acquisition (Dehaene-Lambertz et al., 2018).

### 4.2. The relationship between group-level and individual-level analyses

A second general issue concerns the relationship between group-level and individual analyses. On the one hand, group analyses rely on the spatial averaging across participants of 6mm-smoothed individual images. On the other hand, individual analyses are based on 2mm-smoothed images, and do not require anatomical alignment across brains, allowing for the characterization of single voxels within each participant.

#### 4.2.1. Exclusive sensitivity

A central finding is that, in all regions of interest and in both groups, the large majority of activated voxels (87-98%) were sensitive to only one type of symbol, after subtraction of the appropriate low-level controls. Jointly sensitive voxels were significantly fewer than predicted under the hypothesis of statistical independence, indicating mutual exclusivity between symbol types, rather than a mere scarcity of overlap. This result indicates that the substantial overlap observed in some group-level contrasts, for instance the co-activation of the LOC and IPS by Notes and Signatures, results at least in part from the spatial blurring introduced by averaging across participants, rather than from genuine shared processing at the level of individual voxels (Figure 6).

This pattern extends to musical notation the previously described principle of fine-grained cortical specialization for alphabetic vs Chinese writing systems within the VWFA, also demonstrated using 7-Tesla fMRI (Zhan et al., 2023). It aligns with the broader literature on category-selective patches in the VOTC for faces, objects, and places (Downing & Peelen, 2011; Grill-Spector & Weiner, 2014; Kanwisher et al., 1997). It is also consistent with the neuropsychological dissociations following lesions to the visual cortex (Cappelletti et al., 2000; Kawamura et al., 2000), between word and music reading deficits, and between note and other symbol deficits, dissociations which imply that these categories can be damaged independently at a fine spatial scale.

#### 4.2.2. Graded sensitivity

A related methodological point emerged when we moved from exclusive voxel sensitivity to graded sensitivity, based on the activation amplitude elicited by non-preferred stimuli. Voxels that pass the sensitivity threshold for only one symbol type still show some activation to the other two, and the structure of this activation is itself informative (Part 3.3.5). Thus, the preference of Word-sensitive voxels for Signatures over Notes likely reflect the visual similarity between letters and accidentals or clef symbols, which indeed derive historically from letter shapes (Strayer, 2013; Treitler, 1989). Similarly, the preference of Note-sensitive voxels for Signatures over Words may result from the salient presence of staff lines in both Notes and Signatures, visually distinguishing them both from Words.

Strict thresholding is best suited to reveal the spatial segregation of specialized populations, whereas continuous measures of activation amplitude reveal partial sharing and potential co-processing between categories. The joint use of both approaches is especially informative in regions of macroscopic overlap.

#### 4.2.3. Patterns of selectivity

Both whole-brain and voxel-level analyses within ROIs identified activations selective to one type of symbol. The correspondence between the two approaches took distinct forms for the three types of symbols, each open to a different possible interpretation.

The case of Words may be the simplest. Word-selective voxels are numerous and spatially consistent across participants in the VWFA. Both the group analysis and the individual voxel count therefore converge on the same region. Within the visual cortex, the VWFA is the single region specialized for Words, shared by all literate participants, with low individual variability (Cohen et al., 2002).

The less consistent patterns observed for music may reflect the greater inhomogeneity of stimuli. For instance, Notes include both the notes proper, with variable complexity of melody and rhythm, and the staff lines. They correspondingly activate wider selective areas in the IPS and LOC, giving more space for divergence between types of analysis. Moreover, individual variability in the substrate of music reading may be larger for music than for Words, even among musicians depending on their instrumental practice, mode of education, etc. Such variability may have a different impact on whole-brain assessment of average activation, and on information derived from the collection of the individual most meaningful voxels.

Thus, for Signatures, the group analysis shows selectivity in the right VOTC, while in this region individual voxel counts find Signature-sensitive voxels, but fail to identify voxels that are strictly selective for Signatures. This discrepancy may reflect a real but modest preference for Signatures at the single-voxel level: many voxels show a small, consistent bias toward Signatures over the other two categories, too weak to reach significance under a stringent individual-level threshold, but sufficiently consistent in direction across voxels and participants to sum into a robust whole-brain group-level effect. The right VOTC may encode Signatures through a distributed, low-amplitude bias rather than through a population of strongly selective voxels, a mode of coding that group averaging is better suited to detect.

The opposite pattern holds for Notes, as individual analyses reveal strictly selective voxels in the bilateral LOC and bilateral IPS, whereas group-level selectivity is mainly restricted to the left LOC. This situation illustrates the value of precision imaging (Saxe et al., 2006): Note-selective voxels exist in many regions in individual participants, but in regions where their spatial variability is high (e.g., the IPS, or the right LOC), they are blurred away by group averaging. Because it does not require anatomical alignment, the individual approach can detect selectivity wherever it occurs.

In summary, group averaging excels at detecting effects that are weak in amplitude but spatially consistent across participants, whereas individual-level analysis is better at detecting effects that are strong in amplitude but spatially variable. The congruence observed for Words reflects the special case in which selectivity is both strong and spatially consistent.

### 4.3. Cortical localization of symbol-selective processing

We now turn to the topography of specialization for the three types of visual symbols. Throughout, we draw jointly on group-level contrasts and on the individual-level analyses.

#### 4.3.1. Words

At the group level, the only region selective for Words, as defined by stronger activation than by both Notes and Signatures after subtraction of low-lever controls, was the VWFA in the left VOTC, leaving aside the wider left-hemispheric fronto-temporal reading network. This is a purely ventral profile, consistent with the classical account of the VWFA as a shape-based, position-invariant interface between the visual system and downstream language areas (Cohen et al., 2000; Saygin et al., 2016; Yeatman et al., 2013). Individual-level analyses converged closely with this group result: strictly selective Word voxels were found in the left VOTC, and additionally in the left LOC, forming the posterior tail of the same word-selective population. Within this shared VOTC/LOC territory, Word-selective voxels were overall anterior to Note-selective voxels (Figure 8), an ordering which fits with (Mongelli et al., 2017).

#### 4.3.2. Notes

At the group level, selectivity for Notes was restricted to the left LOC. This localization, rather than to the more anterior VOTC territory recruited by Words and Signatures. Recognizing Word and Signatures benefits from a representation that is largely invariant to retinal position and size (Agrawal & Dehaene, 2025; Dehaene et al., 2004), a property characteristic of anterior VOTC representations, at the summit of a hierarchy progressively discarding spatial information (DiCarlo et al., 2012; Tong & Kim, 2005). In contrast, the pitch of a note is defined by its precise spatial position, incompatible with a position-invariant code. The LOC, situated at an earlier processing stage along the ventral shape-processing hierarchy, preserving more spatial information, and immediately adjacent to the IPS, may retain a more spatially-specific form of shape representation (Sayres & Grill-Spector, 2008; Schwarzlose et al., 2008), and can also more readily interface with the dorsal pathway, well suited for extracting note shape without prematurely discarding position.

The dorsal/IPS contribution to Note-selectivity is unmasked in individual-level analyses, which identified selective Note voxels not only bilaterally in the LOC, but also bilaterally in the IPS. This bilateral LOC-plus-IPS pattern reveals that Note-selectivity spans both the ventral and dorsal streams (Mishkin et al., 1983), and that the dorsal component is too spatially variable across individuals to survive group-level averaging. This fits the visual demands of note processing, which combines shape identification with spatial localization on the staff.

#### 4.3.3. Signatures

At the group level, selectivity for Signatures was found in the right VOTC and the right IPS, a rightward, ventral-plus-dorsal profile distinct from both Words and Notes. The right VOTC focus is the most specific and novel localization result for this symbol type, and is not accounted for by either the word-reading or the note-reading networks. Kawamura et al. (2000) report of a patient impaired in reading clefs and accidentals after stroke offers some clinical support for a dissociable substrate for these symbols, although that case was not itself right-lateralized.

As discussed before, individual-level analyses did not identify selective Signature voxels, in the right VOTC or elsewhere. This may reflect a distributed, low-amplitude preference for Signatures that is consistent enough in direction across voxels and participants to emerge at the group level, but too weak to pass a stringent individual threshold in single units, consistent with the fact that specific categories can be represented even in the absence of selective peak activation (Norman et al., 2006).

### 4.4. Localization of sensitivity to melodic and rhythmic structure

Beyond the localization of symbol-selective processing, a second dissociation concerned the two core dimensions of musical structure conveyed by Notes: melody and rhythm. At the group level, sensitivity to both melodic and rhythmic structure was concentrated in partly overlapping lateral, ventral and posterior occipital regions, extending into the inferior IPS, with a roughly symmetrical distribution across hemispheres. This posterior localization suggests that activations mainly reflect low-level image properties. Bengtsson & Ullén (2006), using a similar design crossing melody and rhythm, also found partially overlapping activation for melody and rhythm in posterior occipital regions. Although they used longer and more complex stimuli and an active keyboard task with musicians, those activations may have reflected similar low-level features as in the present study.

Individual-level analyses showed that melody- and rhythm-sensitive voxels were almost entirely non-overlapping (< 1% joint sensitivity), indicating that, despite their shared posterior localization and shared origin in low-level image statistics, visual features are computed by partially segregated populations of voxels. This suggests that the same principle of fine-grained functional segregation extends from the identity of visual symbols to the structural dimensions they encode.

A further analysis helps clarify the nature of these two effects. When the melody and rhythm contrasts were restricted to voxels already identified as Note-sensitive, the rhythm effect nearly vanished (5% of voxels remaining), whereas the melody effect, though reduced, persisted substantially (27% remaining). Because Notes-sensitive voxels are, by definition, engaged in general note/staff processing, this divergence suggests that the two effects have a different origin. The rhythm effect appears to be driven by voxels outside the note-processing population, consistent with a low-level visual confound: rhythmically complex stimuli differ from simple ones in note density and shape variety, independently of any specifically musical or spatial code. The melody effect, by contrast, is substantially carried by Note-sensitive voxels themselves, suggesting genuine overlap with the spatial, staff-position coding that defines Note-selectivity, in line with the fact that melody is conveyed by the vertical dispersion of note heads.

This picture, however, was quite different across groups: individual-level sensitivity to melody and rhythm was overwhelmingly carried by musicians, with controls showing almost no sensitive voxels. This divergence between the relatively modest expertise effects visible at the group level and the much larger ones revealed by individual analyses is addressed in the following section.

### 4.5. Effects of musical expertise

We now turn to the modulatory role of musical expertise itself, synthesizing effects noted separately throughout the Results. As discussed before, the topography of visual specialization was overall stable across musicians and controls. The effects of expertise should therefore be understood as modulations rather than reorganizations of this shared scaffold. Expertise was sometimes associated with enhanced and sometimes with reduced activation in musicians relative to controls (Boebinger et al., 2021).

#### 4.5.1. Enhanced activation in musicians

The clearest effects concerned the perception of melodic and rhythmic structure. In voxel-level analyses, sensitivity to both dimensions was largely restricted to musicians, with naïve participants showing few sensitive voxels, a striking result given that the task itself did not require reading or interpreting the stimuli. A straightforward hypothesis is that melodic and rhythmic structure is behaviorally meaningful only to musicians, who accordingly attend to these features even under passive viewing, while controls do not perceive them as meaningful structure. An attentional mechanism of this kind may parsimoniously account for the enhanced activation across both the IPS, in charge of spatial attentional control, and in target ventral and posterior regions whose activation receives attentional amplification (Kastner et al., 1999; Lanssens et al., 2022).

However, low-level overactivation may also reflect a refinement of the perceptual encoding in musicians. This account is supported by studies of music-reading expertise. Using ERPs, Wong et al. (2014) found that category selectivity for musical notation emerges with the early C1 component, indexing V1/V2 activity. It is enhanced in music-reading experts relative to novices, at a latency too early to reflect top-down feedback (40–60 msec post-stimulus), favoring perceptual tuning over generic attentional amplification. Consistent with this, Wong & Gauthier (2010a) showed that activity in occipitotemporal regions recruited by musical notation predicts individual differences in behavioral music-reading fluency, again supporting expertise-driven perceptual plasticity. The low-level over-activation for Notes we observe in musicians may thus reflect, at least in part, a comparable sharpening of notation-specific representations in early visual cortex.

Finally, a small left IPS cluster was more activated by Notes in musicians than in controls (Figure 2). This may reflect a tuning of the perceptual processes discussed before, or, alternatively, the role of this region in the visual guidance of gestural control. Indeed, the dorsal visual pathway has been construed not only as devoted to space processing, but also as supporting visuo-motor control (Goodale & Milner, 1992). Activation was stronger in the IPS during music than words reading, in musicians more than in controls (Wong & Gauthier, 2010). This region was showed repetition priming while musicians were listening to music they were about to reproduce, possibly reflecting the translation of notation into motor coordinates (Brown et al., 2013).

#### 4.5.2. Reduced activation in musicians

Other analyses revealed reduced activation in musicians relative to controls in whole-brain analyses: overlapping reductions in the posterior occipital cortex for both Notes and Signatures (Figure 2b andFigure **2**c), and in the VWFA for Words (Figure 2a). Individual voxel-count analyses gave weaker support for this pattern, showing only an overall reduction in the number of sensitive voxels in musicians (*p* = .060). Decreases in the extent or intensity of activations are frequent following intensive task practice (Kelly & Garavan, 2005), for instance with mirror-reading (R. Poldrack, 1998; R. A. Poldrack & Gabrieli, 2001) or radiological expertise (Harley et al., 2009). Similar expertise-driven neural sharpening may explain the reduced activation observed in musicians for Notes and Signatures.

The reduction of VWFA activation for Words in musicians is harder to explain on either account, since both groups were equally literate. We suggest, speculatively, that this may instead reflect competition for cortical territory, with music-reading representations in adjacent regions encroaching on the neighboring VWFA, paralleling reports that literacy reduces face-selective responses in nearby cortex (Dehaene-Lambertz et al., 2018; Feng et al., 2022).

##### Summary

Expertise did not reorganize the topography established in sections 4.3 and 4.4, but modulated it in two opposite ways: enhancing activation in dorsal and thalamic regions during the extraction of melodic and rhythmic structure, through a combination of attentional amplification and perceptual sharpening, and reducing activation in occipital cortex and the VWFA, possibly reflecting neural sharpening, novelty responses in naïve participants, or competition between adjacent specializations. That the most robust expertise effect concerns musical structure rather than symbol identity reinforces the view that expertise chiefly adds a top-down, attentional layer, supplemented, in the case of melody and rhythm, by genuine perceptual tuning, onto a largely stimulus-driven, expertise-independent scaffold of visual specialization.

### 4.6. A multiplexing rationale for voxel-level specialization

In voxel-level analyses, we observed a degree of mutual exclusivity between Words, Notes, and Signatures, and between melody and rhythm. This tendency may reflect the fact that Western musical notation distributes distinct informational dimensions onto visually distinct features: pitch is carried by the vertical position of note heads, while duration is carried by note shape/color and by stems, beams, and flags; and finally, pitch context is carried by symbols of an altogether different form (clefs, accidentals, key signatures). This system keeps informationally independent variables perceptually separable, allowing them be processed independently through distinct neural channels (Garner & Felfoldy, 1970). A similar logic governs other symbolic notations such as the musical jianpu system (Yang et al., 2025), or abugidas and Arabic/Hebrew writing systems (Daniels & Bright, 1996).

### 4.7. Limitations and future directions

Several limitations qualify our conclusions and point to natural extensions of this work. First, our task did not require reading or interpreting the stimuli, which was designed to isolating stimulus-driven, bottom-up specialization. However, it may underestimate top-down and expertise-related effects that would emerge during active, goal-directed reading of more complex materials. This contrasts with word reading, where literacy shapes VWFA responses even under passive viewing, literate and illiterate adults differing in this region without any explicit reading demand (Dehaene et al., 2010). Whether music-reading expertise reaches a comparable level of automaticity, sufficient to influence passive visual responses to notation beyond the melody/rhythm effects reported here, remains an open question requiring more demanding reading tasks. As an aside, we cannot exclude that some visual specialization for musical symbols emerges from informal, passive exposure to notation even without formal training, as has been shown for auditory music-selectivity (Boebinger et al., 2021).

Second, our sample, while adequate to detect the reported group- and individual-level effects with 7-Tesla scanning, is limited in size and heterogeneous in musical background (instrument, training history, mode of musical education), which may reduce power to detect finer-grained modulations of expertise and prevent us from testing whether effects scale continuously with practice rather than reflecting a binary musician/non-musician distinction.

Finally, our design did not test the cross-modal integration between notation and the auditory or motor representations which it is ultimately meant to trigger; combining notation presentation with sound or performance is a natural next step, particularly given that auditory pitch transformations themselves recruit the IPS (Foster et al., 2013; Foster & Zatorre, 2010), raising the possibility that the visual and auditory pitch-space mappings described here converge on a shared multimodal integration parietal substrate.

### 4.8. Conclusion

Combining ultra-high-field imaging with individual-level precision analysis, we describe a tripartite organization for the visual processing of musical notation: Words are processed by a strictly left-lateralized ventral system centered on the VWFA, Notes recruit a bilateral system spanning the dorsal and ventral streams (LOC and IPS), and Signatures occupy an intermediate, right-lateralized position bridging both. This macroscopic dissociation is mirrored, and in part explained, at the voxel level: within each of these territories, populations selective for one symbol type are largely mutually exclusive of those selective for another, indicating that apparent overlap at the group level reflects the interleaving of distinct, rather than shared, neural populations. The same fine-grained, mutually exclusive organization extends to the two core dimensions of musical structure, melody and rhythm.

This topography is established largely independently of musical expertise, consistent with an organization primarily driven by the perceptual features of the stimuli and by the pre-existing functional and anatomical architecture of the visual cortex, rather than by learned associations between symbols and their musical meaning. Expertise instead acts within this shared scaffold, most visibly by sharpening the extraction of melodic and rhythmic structure. Together, these findings suggest that successful graphic notations may be shaped, whether by design or by cultural selection, to exploit the pre-existing organization of the visual cortex, mapping informationally distinct dimensions onto visually and neurally separable channels.

## Supporting information

Supplemental tables of activations

## Author contribution

**SH**: Conceptualization, data curation, formal analysis, investigation, methodology, software, visualization, writing – original draft; **EA**: Methodology, validation, writing – review and editing; **EC**: Validation, writing – review and editing; **SGM**: Investigation, writing – review and editing; **RZ**: Supervision, conceptualization, methodology, access to imaging and analysis platforms, validation, writing – review and editing; **LC**: Supervision, conceptualization, formal analysis, methodology, software, validation, visualization, writing – original draft.

## AI declaration

Several generative artificial intelligence models (ChatGPT, Claude, Gemini, and Mistral), in versions spanning the period from October 2023 to September 2026, were used during this research project to write code for experiments and analyses, summarize bibliographic references, and rephrase or translate written passages. All generated outputs were reviewed, verified, and corrected by the authors, who assume full responsibility for the content.

## Acknowledgements

We are also grateful to the Neuro MRI technician team (Ilana Leppert & Mike Ferreira (MR Research Assistant), Ronaldo Lopez, Soheil Mollamohseni Quchani & David Costa (Research Technician)) for their help to scan and to manage our participants. We also would like to thank Christophe Pallier and Thomas Dighiero for their help in the data analysis. Finally, we thank all participants for their engagement.

