## Supplemental tables of activations for "Brain Specializations for Reading Music and Words: A 7-Tesla fMRI Study in Musicians and Non-Musicians"

### Supplementary materials

| Contrasts | Regions | Peak coordinates (MNI) | Peak *Z*-values |
|---|---|---|---|
| **Words > scrambled Words** | Left inferior temporal gyrus | -45 -47 -17 | >8 |
| | Left middle temporal gyrus | -53 -47 14 | 6.85 |
| | Left superior temporal pole | -53 12 -12 | 5.49 |
| | Left inferior temporal gyrus | -38 -9 -41 | 5.36 |
| | Right middle temporal gyrus | 57 -38 6 | 5.12 |
| | Left superior parietal lobule | -33 -62 56 | 5.03 |
| | Left precentral gyrus | -57 -6 45 | 4.93 |
| | Left inferior frontal gyrus | -44 36 0 | 4.34 |
| | Right superior temporal pole | 51 15 -14 | 4.23 |
| | Right calcarine sulcus | 9 -95 12 | 4.08 |
| | Right inferior frontal gyrus | 44 15 26 | 4.00 |
| | Right angular gyrus | 32 -59 42 | 3.67 |
| | Left supplementary motor area | -2 3 63 | 3.61 |
| | Lingual gyrus | 2 -81 0 | 3.32 |
| **(Words > scrambled Words) x (controls > musicians)** | Left fusiform gyrus | -45 -51 -17 | 4.62 |
| **Notes > scrambled Notes** | Left middle occipital gyrus | -50 -80 -2 | > 8 |
| | Left superior parietal lobule | -26 -72 29 | > 8 |
| | Right inferior occipital gyrus | 47 -78 -5 | > 8 |
| | Right superior parietal lobule | 24 -60 57 | 6.60 |
| **(Notes > scrambled Notes) x (musicians > controls)** | Left thalamus | -20 -26 9 | 4.65 |
| | Left superior parietal lobule | -33 -59 53 | 4.34 |
| **(Notes > scrambled Notes) x (controls > musicians)** | Right inferior occipital gyrus | 38 -90 -14 | 6.14 |
| | Left fusiform gyrus | -27 -68 -11 | 5.85 |
| | Left middle occipital gyrus | -27 -104 0 | 5.00 |
| **Signatures > scrambled Signatures** | Right inferior temporal gyrus | 48 -74 -9 | > 8 |
| | Left inferior temporal gyrus | -47 -68 -6 | 6.31 |
| | Left superior parietal lobule | -23 -66 54 | 5.97 |
| | Left fusiform gyrus | -30 -50 -15 | 4.73 |
| **(Signatures > scrambled Signatures) x (controls > musicians)** | Right fusiform gyrus | 44 -60 -18 | 5.26 |
| | Left middle occipital gyrus | -23 -105 6 | 4.94 |
| | Right inferior occipital gyrus | 32 -84 -2 | 4.92 |
| | Left inferior occipital gyrus | -17 -105 -9 | 4.23 |
| | Left fusiform gyrus | -44 -74 -15 | 4.12 |

**Table 1 : Sensitivity for different types of symbols**

List of brain regions sensitive to three categories of symbols (Words, Notes and Signatures), and differences between groups, including the coordinates of their activation peaks and their Z-values.

| Contrasts | Regions | Peak coordinates (MNI) | Peak *Z*-values |
| --- | --- | --- | --- |
| **(Words > scrambled Words) – (Notes > scrambled Notes)** | Left inferior temporal gyrus | -45 -47 -17 | > 8 |
| | Left middle temporal gyrus | -53 -47 14 | 6.14 |
| | Left fusiform gyrus | -33 -11 -35 | 5.73 |
| | Right calcarine sulcus | 8 -98 9 | 5.46 |
| | Left inferior frontal gyrus | -50 15 33 | 4.68 |
| | Left superior temporal pole | -54 17 -14 | 4.62 |
| | Right middle temporal gyrus | 68 -50 8 | 4.36 |
| **(Words > scrambled Words) – (Signatures > scrambled Signatures)** | Left inferior temporal gyrus | -45 -47 -17 | 7.01 |
| | Left middle temporal gyrus | -54 -44 8 | 5.15 |
| | Left superior temporal pole | -54 17 -14 | 4.95 |
| | Right middle temporal gyrus | 57 -38 6 | 4.64 |
| | Left inferior frontal gyrus | -44 18 26 | 3.84 |
| **(Notes > scrambled Notes) - (Words > scrambled Words)** | Right inferior occipital gyrus | 48 -75 -5 | > 8 |
| | Left middle occipital gyrus | -50 -78 0 | 6.68 |
| | Right superior parietal lobule | 24 -59 59 | 3.59 |
| | Left superior parietal lobule | -20 -71 53 | 3.56 |
| **(Notes > scrambled Notes) - (Signatures > scrambled Signatures)** | Left middle occipital gyrus | -48 -83 0 | 4.62 |
| **(Signatures > scrambled Signatures) - (Words > scrambled Words)** | Right inferior occipital gyrus | 48 -75 -8 | > 8 |
| | Left fusiform gyrus | -27 -48 -11 | 5.77 |
| | Left middle occipital gyrus | -33 -87 21 | 4.92 |
| | Left inferior occipital gyrus | -41 -72 -2 | 4.01 |
| | Left superior parietal lobule | -20 -71 54 | 3.75 |
| **(Signatures > scrambled Signatures) - (Notes > scrambled Notes)** | Right fusiform gyrus | 35 -45 -20 | 5.79 |
| | Right superior parietal lobule | 32 -72 53 | 4.28 |
| | Right inferior temporal gyrus | 57 -45 -11 | 4.21 |
| | Left fusiform gyrus | -36 -41 -20 | 4.13 |

**Table 2 : Preference for different types of symbols**

List of brain regions showing a preference for one category of symbol (Words, Notes and Signatures) over another, including the coordinates of their activation peaks and their Z-values.

| Contrasts | Regions | Peak coordinates (MNI) | Peak *Z*-values |
| --- | --- | --- | --- |
| **melody sensibility** | Right middle occipital gyrus | 48 -78 3 | 6.00 |
| | Left middle occipital gyrus | -48 -86 5 | 4.72 |
| | Right lingual gyrus | 26 -86 -6 | 4.56 |
| | Right calcarine sulcus | 23 -83 15 | 4.38 |
| | Left middle occipital gyrus | -21 -86 17 | 4.17 |
| **melody sensibility (musicians > controls)** | Right superior parietal lobule | 18 -53 56 | 4.11 |
| | Left superior parietal lobule | -20 -71 57 | 3.96 |
| | Left middle occipital gyrus | -33 -89 26 | 3.94 |
| | Right superior occipital gyrus | 24 -71 42 | 3.38 |
| **rhythm sensibility** | Left fusiform gyrus | -38 -74 -16 | 7.40 |
| | Right inferior occipital gyrus | 35 -75 -9 | 6.87 |
| **Rhythm sensibility (musicians > controls)** | Left thalamus | -20 -35 2 | 5.35 |

**Table 3 : Sensitivity for different types of musical structures**

List of brain regions sensitive to musical structures (melody and rhythm), and differences between groups, including the coordinates of their activation peaks and their Z-values.
